# Targeted Immunomodulation of Glioblastoma using Interleukin-2-Functionalized Heparin-Coated Iron Oxide Nanoparticles

**DOI:** 10.64898/2026.12.18.775088

**Authors:** Shiji Raju, Manon H Jones, Rhiannon M F Morris, Mathew Clement, Oommen P. Oommen

**Affiliations:** Tampere Institute for Advanced Study, Tampere University, Tampere, Finland; Faculty of Medicine and Health Technology, Tampere University, Tampere, Finland; Division of Infection and Immunity, School of Medicine, Cardiff University, Cardiff, CF14 4XN; Systems Immunity Research Institute, School of Medicine, Cardiff University, Cardiff, CF14 4XN; School of Pharmacy and Pharmaceutical Sciences, Cardiff University, Cardiff, UK

**Keywords:** glioblastoma, interleukin-2, heparin, iron oxide nanoparticles, T cell infiltration, immunotherapy

## Abstract

Glioblastoma (GBM) remains resistant to immunotherapy owing to limited T cell infiltration and an immunosuppressive, myeloid-dominated tumor microenvironment. Interleukin-2 (IL-2) stimulates T cell proliferation and effector function, but its therapeutic application is limited by systemic toxicity, poor tumor accumulation, and potential expansion of regulatory T cells. Here, we engineered heparin-coated superparamagnetic iron oxide nanoparticles (HP-SPIONs) for IL-2 delivery in GBM. IL-2 was conjugated to HP-SPIONs via thiol–maleimide chemistry to yield stable HP-SPIONs-IL2. Transmission electron microscopy revealed spherical to quasi-spherical nanoparticles with a core diameter of ∼10 nm, while dynamic light scattering indicated hydrodynamic diameters of 110–120 nm, with colloidal stability maintained over six months. Bioconjugation did not compromise IL-2 bioactivity, as both free IL-2 and HP-SPIONs-IL2 induced comparable, concentration-dependent proliferation of primary human T lymphocytes and the murine T cell line CTLL-2. Furthermore, both HP-SPIONs and HP-SPIONs-IL2 elevated reactive oxygen species (hydrogen peroxide and hydroxyl radicals) and enhanced TNF-α secretion in macrophages, whereas only HP-SPIONs-IL2 increased granzyme B production in human T cells. Following cervical subcutaneous administration in C57BL/6 mice bearing orthotopic SB-28 GBM tumors, both formulations increased CD3+ and CD4+ T cell infiltration, with a more pronounced effect observed following HP-SPIONs-IL2 treatment. Notably, HP-SPIONs-IL2 significantly reduced GFP-positive tumor area. These findings highlight the intrinsic immunomodulatory activity of HP-SPIONs and the potential therapeutic benefit of IL-2 conjugation in driving T cell infiltration and antitumor efficacy in GBM.

## 1. Introduction

Immune checkpoint blockade and other T cell-directed immunotherapies have transformed the treatment of several solid malignancies, yet comparable clinical benefits remain elusive in glioblastoma (GBM) [1]. The GBM microenvironment is profoundly immunosuppressive, with low T cell infiltration [1]. Tumor-associated macrophages (TAMs), derived from resident microglia, border-associated macrophages, and recruited peripheral monocytes, account for approximately 30% of tumor mass and up to 80% of immune cells [2, 3]. T cells comprise only ∼0.9% of all cells and 10–15% of immune cells, and are often confined to perivascular regions [4]. Intracranial tumors can also induce T cell sequestration in bone marrow [5], while radiotherapy, temozolomide, and corticosteroids may contribute to lymphopenia [6].

TAMs, myeloid-derived suppressor cells, regulatory T cells (Tregs), and malignant cells impair T cell priming, expansion, and cytotoxic function [3, 7]. Transforming growth factor beta (TGF-β) restricts T cell trafficking, while TAM-derived CCL2 recruits suppressive populations [8]. Defective antigen presentation, inhibitory PD-1/PD-L1 and CTLA-4/CD80/CD86 signaling, and sustained exposure to IL-10 and TGF-β drive progressive T cell dysfunction [2, 9, 10]. Chronically stimulated GBM-infiltrating T cells exhibit impaired proliferation and effector activity and express multiple inhibitory receptors, including PD-1, TIM-3, LAG-3, CTLA-4, TIGIT, and VISTA [11]. Poor T cell infiltration [12], coupled with progressive exhaustion, contributes to the limited efficacy of immune checkpoint blockade in GBM [11]. Although anti-PD-1 therapy has demonstrated efficacy in several immunologically responsive solid cancers, phase III GBM trials, including CheckMate 143, 548, and 498, have failed to demonstrate meaningful clinical benefit [13–15]. Checkpoint blockade alone is therefore insufficient to reinvigorate the immune environment when the few tumor-reactive T cells that do infiltrate the tumor encounter multiple redundant suppressive mechanisms [13–15]. Recent clinical observations reinforce this concept. Spatial profiling of recurrent GBM after oncolytic virus treatment demonstrated deep and persistent CD4+ and CD8+ T cell infiltration, expansion of pre-existing tumor-infiltrating T cell clones, and sustained interactions between cytotoxic T cells and malignant cells [16]. Greater proximity of granzyme B+ T cells to apoptotic tumor cells was associated with longer progression-free survival [16]. Together, these findings indicate that the abundance, spatial distribution, and functional state of intratumoral T cells are key determinants of antitumor immunity and support sustained T cell infiltration as a foundation for effective combination immunotherapy.

Interleukin-2 (IL-2) is a potent immunostimulatory cytokine that promotes T cell proliferation, survival, and differentiation toward cytotoxic effector phenotypes through activation of Janus kinase–signal transducer and activator of transcription (JAK–STAT) and mechanistic target of rapamycin (mTOR) signaling pathways [17]. These properties make IL-2 particularly attractive for GBM, where limited recruitment and functional impairment of cytotoxic T cells are the major barriers to effective antitumor immunity. However, systemic IL-2 therapy is constrained by its short circulating half-life, limited tumor accumulation, and the need for repeated high-dose administration, which can cause severe toxicities, including vascular leak syndrome [18, 19]. Emerging evidence demonstrates that spatially restricting IL-2 to the tumor microenvironment (TME) effectively circumvents these systemic liabilities while preserving localized efficacy. Systemically administered, bone-marrow-derived myeloid cells engineered to secrete IL-2 successfully cross the blood–brain barrier (BBB), enhance the trafficking and activation of cytotoxic T and NK cells, and induce a pro-inflammatory transcriptional program within the GBM TME [20]. Critically, this targeted delivery increases interferon-gamma (IFN-γ) and STAT1 expression without inducing immune checkpoint markers (such as LAG-3 or TIM-3) or driving significant regulatory T cell (Treg) expansion during the treatment period [20]. Similarly, local expression of IL-2 mediated by an oncolytic herpes simplex virus increases intratumoral T cell infiltration and prolongs overall survival in orthotopic GBM models, without inducing detectable systemic toxicity or expanding local Tregs [21]. Despite these advances, unlocalized IL-2 therapeutic strategies remain double-edged. Because IL-2 is not intrinsically selective for cytotoxic effectors, engagement of the high-affinity IL-2 receptor can expand Tregs, ultimately dampening antitumor responses [22]. Illustrating this limitation, systemically delivered IL-2 conjugated to an L19 antibody failed to suppress tumor growth in orthotopic GBM models [23]. Together, these findings support investigating localized IL-2 activity while monitoring systemic toxicity and Treg expansion.

Heparin (HP) is a promising biopolymer for engineering nanocarriers to deliver biologics across the BBB and for localizing IL-2 within the GBM TME. We have recently demonstrated that heparin-derived nanoparticles readily cross the BBB and target GBM in orthotopic models [24]. We discovered that these nanoparticles are efficiently internalized by patient-derived glioma stem cells in a PDX model and preferentially target therapeutically resistant mesenchymal-like GBM subtypes [25]. These properties make HP-coated superparamagnetic iron oxide nanoparticles (HP-SPIONs) an attractive platform for IL-2 delivery in GBM. Notably, human IL-2 interacts with heparin and highly sulfated heparan sulfate without compromising its biological activity or IL-2 receptor binding [26]. This interaction suggests that HP-SPIONs may retain bioactive IL-2 and support localized cytokine presentation. In addition to serving as drug carriers, heparin-based nanomaterials can modulate the GBM microenvironment. Furthermore, the surface presentation of heparin on nanoparticles directly influences innate immune responses [27]. We showed that the HP-SPIONs induce a pro-inflammatory M1-like macrophage phenotype, including in macrophages previously polarized toward an immunosuppressive M2-like state [27]. Together, these findings support the use of heparin-based nanoparticles as therapeutic agents and multifunctional carriers capable of modulating both tumor and myeloid cell states.

Building on these observations, we hypothesized that IL-2 conjugation to HP-SPIONs could address both insufficient T cell infiltration and the myeloid-dominated immunosuppressive microenvironment. We investigated whether the platform retained IL-2 bioactivity, modulated macrophage responses, and increased intratumoral T cell abundance following cervical subcutaneous administration in an orthotopic GBM model.

## 2. Materials and methods

### 2.1. Materials

Heparin sodium salt from porcine intestinal mucosa, 1-(2-aminoethyl)maleimide hydrochloride, ferric chloride hexahydrate (FeCl ·6H O), ferrous chloride tetrahydrate (FeCl ·4H O), methanol (CH OH), (3-aminopropyl)triethoxysilane (APTES), sodium hydroxide (NaOH), hydrochloric acid (HCl), 1-ethyl-3-(3-dimethylaminopropyl)carbodiimide hydrochloride (EDC), N-hydroxysuccinimide (NHS), nuclear fast red solution, and 2′,7′-dichlorofluorescin diacetate were purchased from Sigma-Aldrich (St. Louis, MO, USA). Dulbecco’s Modified Eagle Medium (DMEM), Roswell Park Memorial Institute (RPMI) 1640 medium (ATCC modification), heat-inactivated fetal bovine serum (FBS), antibiotic-antimycotic mixture (penicillin, streptomycin, and amphotericin B), phosphate-buffered saline (PBS), 2-iminothiolane hydrochloride, acridine orange, ethidium bromide solution, trehalose, and paraformaldehyde were obtained from Thermo Fisher Scientific (Waltham, MA, USA). Ficoll-Paque™ PLUS Media (Cytiva) was purchased from Fisher Scientific (Waltham, MA, USA). Recombinant human interleukin-2 (IL-2) was obtained from PeproTech (Rocky Hill, NJ, USA). The mouse cytotoxic T lymphocyte cell line CTLL-2 was purchased from Cytion. The mouse macrophage cell line IC-21 was obtained from the ATCC. The human glioblastoma cell lines U-87 MG and LN-229, as well as the human monocytic leukemia cell line THP-1, were previously purchased from ATCC and maintained at Tampere University.

### 2.2. Preparation of maleimide-functionalized heparin

Heparin (708 mg; 1.2 mmol), EDC (115.02 mg; 0.6 mmol), and NHS (69.06 mg; 0.6 mmol) were dissolved in 150 mL of distilled water and allowed to react for 2 h under magnetic stirring. The pH was monitored throughout the reaction and maintained between 5.3 and 6.0. After 2 h, 1-(2-aminoethyl)maleimide hydrochloride (0.6 mmol) was added to the reaction mixture, and the reaction was allowed to proceed overnight with the pH maintained between 6.0 and 7.0. The reaction mixture was dialyzed using Spectra/Por dialysis tubing (MWCO 3,500 Da; Spectrum Laboratories, CA, USA) for 72 h. During the first 24 h, dialysis was performed against distilled water containing 100 mM NaCl adjusted to pH 3.5 with HCl, followed by dialysis against distilled water containing 100 mM NaCl for the next 24 h, and finally against distilled water alone for an additional 24 h. The final conjugate was freeze-dried and stored at 4 °C until further use. The success of the conjugation was analyzed using UV–visible spectroscopy (UV-3600 Plus, Shimadzu, Japan), nuclear magnetic resonance (¹H NMR) spectroscopy (500 MHz JEOL NMR spectrometer, JEOL Ltd., Japan), and Fourier-transform infrared (FTIR) spectroscopy (PerkinElmer, USA). The percentage of maleimide modification on heparin was determined by measuring the absorbance of the conjugate (5 mg/mL) at 290 nm and using the linear equation obtained from a maleimide standard calibration curve.

### 2.3. Fabrication of HP-SPIONs-IL2

#### 2.3.1. Heparin functionalization of SPIONs

Amine-functionalized SPIONs were coated with maleimide-functionalized heparin using EDC/NHS coupling chemistry. In a typical reaction, the maleimide–heparin conjugate (380 mg; 0.64 mmol), EDC (61.34 mg; 0.32 mmol), and NHS (36.83 mg; 0.32 mmol) were dissolved in 380 mL of distilled water under magnetic stirring, and the pH was maintained between 6.0 and 6.2 for 2 h. Subsequently, APTES-coated SPIONs (760 mg) were added to the reaction mixture, and the suspension was stirred overnight while maintaining the pH between 5.3 and 6.3. Larger SPION aggregates were removed by placing a neodymium magnet adjacent to the reaction vessel for 5 min. The remaining smaller SPIONs in the supernatant were collected and dialyzed for 24 h, followed by freeze-drying. The dried heparin-coated SPIONs (HP-SPIONs) were washed three times with PBS and collected using a neodymium magnet after each wash to remove unbound heparin. Finally, the washed HP-SPIONs were dispersed in a limited amount of water and freeze-dried for further use.

#### 2.3.2. Conjugation of IL-2 to HP-SPIONs

To prepare HP-SPIONs-IL2, IL-2 (200 µg) was dissolved in 8 mL of 4 mM PBS–EDTA and thiolated using 2-iminothiolane hydrochloride (Traut’s reagent) according to the manufacturer’s protocol (Thermo Fisher Scientific). The thiolated IL-2 was separated from excess Traut’s reagent using a desalting column (Thermo Scientific Zeba™ Spin Desalting Column) and immediately added to 40 mg of HP-SPIONs dispersed in 5 mL of sodium phosphate buffer. The thiol–maleimide conjugation reaction was allowed to proceed for 1 h under gentle stirring. Following conjugation, the IL-2–conjugated nanoparticles were collected using a neodymium magnet, and the supernatant was analyzed for free IL-2 by ELISA. A sigmoidal Boltzmann standard curve was generated using absorbance values obtained from a series of known IL-2 concentrations. The resulting nonlinear equation was used to determine the concentration of free IL-2 in the supernatant, which was subsequently used to indirectly quantify the amount of IL-2 bound to the HP-SPIONs. The encapsulation efficiency of HP-SPIONs-IL2 was calculated using the following formula [28]:

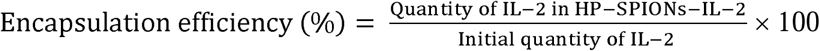

The collected HP-SPIONs-IL2 were washed once with 2 mL of PBS and recollected using a neodymium magnet. Finally, the nanoparticles were dispersed in 1 mL of 10% (w/v) trehalose in sodium phosphate buffer, aliquoted into vials, and stored at −20 °C.

### 2.4. Animals and orthotopic glioblastoma implantation

Female C57BL/6J WT mice (6 weeks of age) were purchased from Charles River (JAX strain #000664) and were used to establish an immunocompetent syngeneic model of glioblastoma (GBM). Mice were orthotopically implanted with 5 × 10³ murine SB28 glioblastoma cells into the brain using stereotactic surgery (n = 4 per group). Following implantation, animals were monitored for general health, body weight, and clinical signs of tumor progression. Nanoparticles were administered subcutaneously into the scruff of the neck, adjacent to the cervical lymphatic drainage region, at a dose of 5 mg/kg. Treatment commenced on day 9 following intracranial SB28 implantation and was repeated every three days, with injections administered on days 9, 12, and 15 post-implantation. Each HP-SPIONs-IL2 injection contained the equivalent of 0.6075 µg IL-2. (This work was conducted under UK Home Office Project License PP9348382.)

### 2.5. Brain tissue preparation and immunofluorescence

Following euthanasia, brains were harvested and fixed with 4% neutral-buffered formalin saline after whole-mouse perfusion with PBS. Whole brains were embedded in paraffin and sectioned at a thickness of 5 µm. Immunofluorescence staining was performed as previously described [29]. Sections were stained using an automated system with BOND RX (Leica Biosystems). Antigen retrieval was performed using BOND ER2 Solution (Leica Biosystems). Endogenous peroxidase activity was quenched using 1% H2O2 (Sigma-Aldrich). Non-specific binding was blocked using 10% goat serum (Sigma-Aldrich). Sections were then incubated with anti-CD3 (clone ARC51750, ABclonal), anti-GFP (ab290, Abcam), anti-CD4 (clone 4SM95, Invitrogen) and anti-FoxP3 (clone D6O8R, Cell Signalling Technology) for 50 min at room temperature. Bound primary antibodies were detected using Rabbit IgG VisUCyte (Bio-Techne) or ImmPRESS HRP Goat Anti-Rat IgG Polymer (Vector Labs), followed by incubation with Tyramide Conjugates (Biotium) to generate fluorescence signals at 405, 488, 594 and 655 nm. Nuclei were stained with Hoechst 33342 (Thermo Fisher Scientific). Slides were mounted using Vectashield Vibrance (Vector Labs) and imaged at ×20 magnification using an Axio Scan.Z1 Slide Scanner (Zeiss) with a Plan-Apochromat Objective 20×/0.8 NA (Zeiss).

### 2.6. Quantification of tumor burden and T cell infiltration

For assessment of tumor mass, serial FFPE brain sections were collected at 50 µm intervals across the tumor-bearing region and stained for GFP as described above. GFP+ tumor regions were identified and the area quantified using QuPath (version 0.7.0) [30]. Measurements were ordered according to their position within the serial sectioning sequence to assess the spatial distribution of tumor throughout the sampled brain region. Immune-cell infiltration was quantified within the defined tumor region by identifying CD3+, CD4+ and CD4+/FoxP3+ cells. Cell densities were calculated as the number of positively stained cells per mm² of tumor tissue. The proportion of CD4+ T cells co-expressing FoxP3 was also determined to assess the relative abundance of regulatory T cells within the tumor microenvironment. Quantitative comparisons were performed between vehicle-treated, HP-SPION-treated and HP-SPIONs-IL2-treated animals to determine the effects of nanoparticle-mediated IL-2 delivery on tumor burden and intratumoral T cell infiltration.

## 3. Results and discussion

### 3.1. Synthesis and physicochemical characterization of HP-SPIONs-IL2

We synthesized HP-SPIONs in two sequential steps: (i) synthesis of amine-functionalized bare SPIONs and (ii) covalent grafting of maleimide-functionalized HP. Specifically, SPIONs were synthesized by co-precipitation, in which two equivalents of ferric chloride and one equivalent of ferrous chloride were reacted under alkaline conditions (NaOH) under a nitrogen atmosphere to form Fe□O□ nanoparticles [31–34]. The freshly prepared bare SPIONs were isolated using an external magnet and washed sequentially with deionized water, an isopropanol–distilled water mixture, and acetone to remove unreacted salts. The SPIONs were then coated with 3-aminopropyltriethoxysilane (APTES) [31–33], to introduce amine groups onto the nanoparticle surface. The amine-functionalized SPIONs (SPION-NH□) were washed with methanol to remove unreacted APTES and collected using a neodymium magnet. Bare SPIONs displayed a zeta potential of −27.5 mV; after silanization, the zeta potential shifted to −9.7 mV, consistent with the introduction of surface amine groups (Figure 1F). The FTIR spectrum of SPION-NH exhibited a new absorption band at 994 cm⁻¹, attributed to Si–O vibrations, confirming successful silanization of the SPION surface (Figure S1) [31, 32].

**Figure 1.**
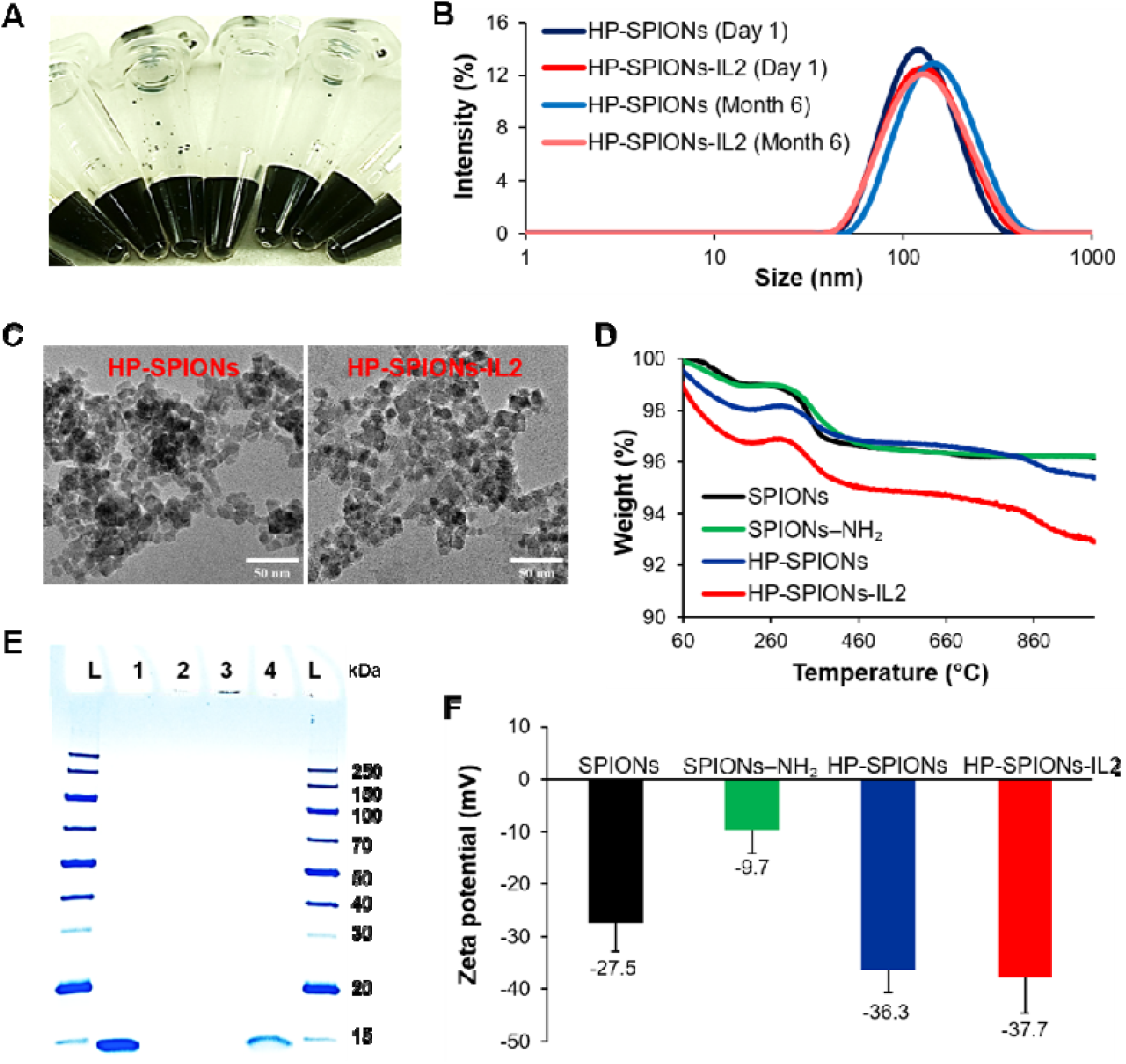
Characterization of HP-SPIONs-IL2. (A) Photograph of HP-SPIONs-IL2 aliquoted into small vials for storage. (B) Hydrodynamic diameter of the nanoparticles measured on day 1 and after 6 months of storage, demonstrating colloidal stability. (C) TEM images of HP-SPIONs and HP-SPIONs-IL2. (D) TGA profiles of the nanoparticles. (E) SDS–PAGE analysis visualized using a UV transilluminator showing the protein ladder (L), IL-2 (lane 1), HP-SPIONs (lane 2), HP-SPIONs-IL2 (lane 3), and physically mixed HP-SPIONs and IL-2 without thiolation (lane 4). (F) Zeta potential measurements obtained during the sequential synthesis and surface modification steps involved in the preparation of HP-SPIONs-IL2.

Next, we coated the SPION surface with maleimide-functionalized heparin to generate HP-SPIONs (Scheme 1). Surface amine groups were used for covalent heparin grafting via carbodiimide coupling. Before grafting, maleimide-functionalized HP was prepared by coupling 1-(2-aminoethyl)maleimide to the carboxylate backbone of HP (Scheme 1) [35]. The UV–visible spectrum of the heparin–maleimide conjugate showed a characteristic absorption peak at 291 nm, indicating incorporation of maleimide onto the HP backbone (Figure S2A) [35]. Successful conjugation was further confirmed by 1H NMR analysis, which showed a new singlet corresponding to olefinic protons at 6.73 ppm (Figure S3). The degree of maleimide modification was estimated to be 10% by UV–visible spectroscopy at 291 nm using a maleimide standard curve (Figure S2B).

#### Scheme 1. Schematic illustration of the bio-fabrication chemistry of HP-SPIONs-IL2.

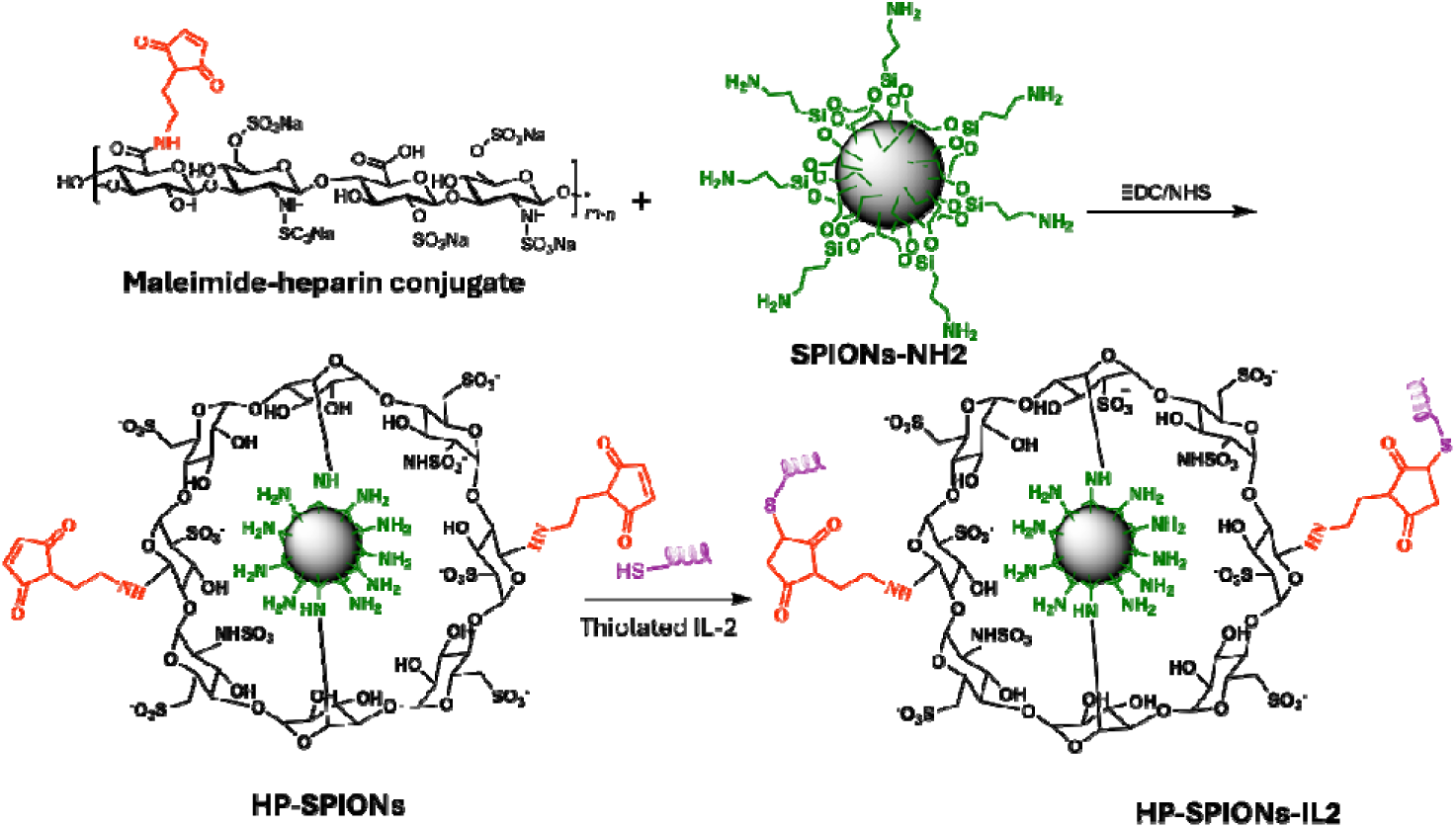

Maleimide-functionalized HP was then grafted onto SPION-NH via carbodiimide chemistry to generate stable HP-SPIONs. Successful HP coating was evident from the high dispersibility and stability of the nanoparticles in water and saline. Dynamic light scattering showed a hydrodynamic diameter of 113 nm, while the zeta potential shifted from −9.7 mV for SPION-NH□ to −36.3 mV for HP-SPIONs, consistent with the increased anionic surface character imparted by HP (Figure 1B and 1F). FTIR analysis showed characteristic bands at 1219 cm⁻¹, corresponding to S=O stretching of sulfate groups, 1036 cm⁻¹, attributed to C–O–C stretching, and 817 cm⁻¹, assigned to C–O–S vibration associated with the sulfated aminohexose groups of HP following immobilization. Collectively, these characteristic bands support the successful surface functionalization of the nanoparticles [36, 37], (Figure S1). The characteristic Fe–O stretching band remained visible at approximately 576–589 cm⁻¹ throughout functionalization, indicating preservation of the iron oxide core [32]. Collectively, the FTIR, DLS, and zeta-potential data confirmed successful SPION silanization and HP coating without altering the crystalline iron oxide framework.

As the final fabrication step, thiol groups were introduced into IL-2 using 2-iminothiolane hydrochloride (Traut’s reagent) according to the manufacturer’s protocol (Thermo Fisher Scientific). Thiolated IL-2 was then conjugated to maleimide-functionalized HP-SPIONs via a thiol–maleimide coupling reaction. IL-2 conjugation was validated by SDS–PAGE (Figure 1E). Native IL-2, used as a positive control in lane 1, produced a band at 15.5 kDa, whereas HP-SPIONs without IL-2 (lane 2, negative control) showed no protein band. Following conjugation, the 15.5-kDa band was absent, with only a faint signal retained in the loading well (lane 3), consistent with nanoparticle-bound IL-2. Because HP can bind IL-2, we also examined noncovalent association by mixing HP-SPIONs with native IL-2 without thiolation. A low-intensity band at 15.5 kDa was observed in lane 4, indicating partial adsorption of IL-2 to HP that was disrupted during electrophoresis. These results support successful covalent immobilization of IL-2 on HP-SPIONs through thiol–maleimide chemistry. IL-2 conjugation efficiency was quantified by ELISA. After conjugation, the nanoparticles were isolated using a neodymium magnet, and free IL-2 in the supernatant was quantified using a standard curve fitted with a sigmoidal Boltzmann model (Figure S4). The conjugation efficiency was 98.5%. The hydrodynamic diameters of HP-SPIONs and HP-SPIONs-IL2 were 113 and 117 nm, respectively (Figure 1B), while the zeta potential changed only slightly from −36.3 to −37.7 mV after IL-2 immobilization, indicating minimal effects on particle size and surface charge (Figure 1F). After six months of storage at −20 °C, reconstituted HP-SPIONs and HP-SPIONs-IL2 exhibited hydrodynamic diameters of 171 and 147 nm, respectively, indicating good long-term colloidal stability [38]. TEM further showed that both formulations were predominantly spherical to quasi-spherical, with an average core diameter of approximately 10 nm (Figure 1C). The clustered appearance likely reflects magnetic interactions between particles and aggregation during sample drying for TEM analysis [39].

Thermogravimetric analysis (TGA) was performed to assess nanoparticle thermal stability and surface modification (Figure 1D). All formulations exhibited gradual weight loss between 60 and 1000 °C. SPIONs showed a total weight loss of ∼4%, attributable primarily to the removal of adsorbed water and surface hydroxyl groups between 200 and 250 °C. SPION-NH□ showed a similar profile, although the major weight-loss region extended to ∼400 °C, consistent with thermal degradation of the APTES coating. HP-SPIONs showed slightly greater weight loss (∼5%), supporting the presence of surface-bound polysaccharide. HP-SPIONs-IL2 exhibited the greatest weight loss (∼7%), consistent with increased organic content following IL-2 conjugation. Together, these data further support successful sequential surface functionalization while demonstrating good thermal stability.

### 3.2. Blood compatibility of HP-SPIONs-IL2

The hemocompatibility of the nanocarriers is of paramount importance for their successful clinical translation [40]. We evaluated the hemocompatibility of HP-SPIONs and HP-SPIONs-IL2 using hemolysis and plasma recalcification time (PRT) assays (Figure 2). Human red blood cells (RBCs) were incubated with 10, 100, or 200 µg/mL HP-SPIONs or HP-SPIONs-IL2 for 2 h at room temperature. Both formulations caused minimal erythrocyte membrane disruption, with hemolysis remaining below 1% even at 200 µg/mL (Figure 2A).

**Figure 2.**
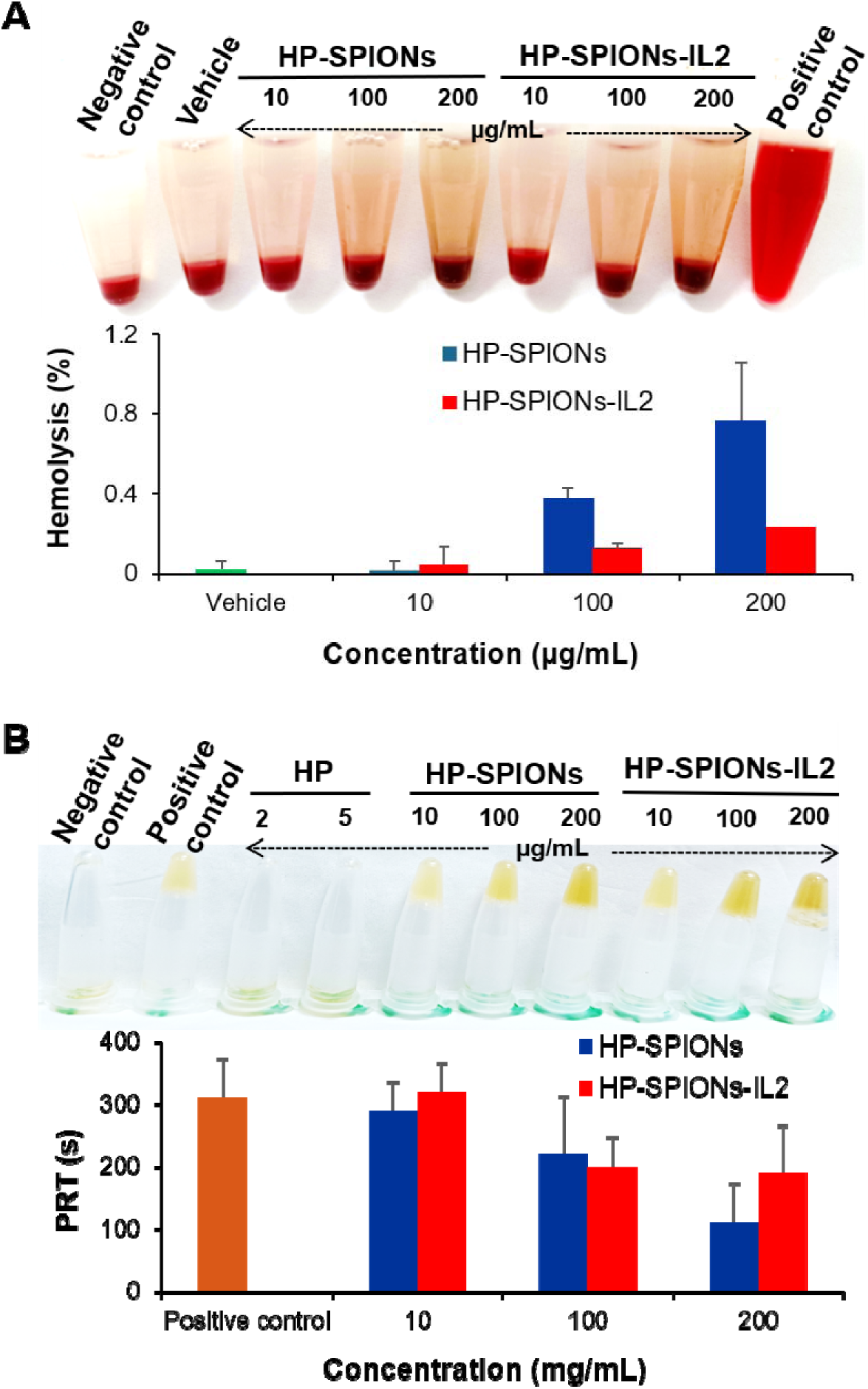
Hemocompatibility assessment of HP-SPIONs-IL2. (A) Representative photograph and quantitative analysis of the hemolysis assay performed using increasing concentrations of HP-SPIONs-IL2, expressed as HP-SPIONs-equivalent concentrations. Negative (PBS) and positive (water) controls were included, while vehicle (PB with 0.45% saline) served as the assay control. Hemolysis percentages are presented as mean ± SD. (B) Representative photograph and quantitative analysis of plasma recalcification time (PRT) following treatment with increasing concentrations of HP-SPIONs-IL2. Calcium chloride-treated plasma served as the positive control, whereas plasma without calcium chloride served as the negative control. Heparin (HP), used as an anticoagulant control, was included for comparison. PRT values are presented as mean ± SD.

According to ASTM F756-17, materials with a hemolytic index of ≤2% are classified as nonhemolytic [41]. Thus, HP-SPIONs-IL2 showed excellent blood compatibility under the tested conditions.

The effect of HP-SPIONs-IL2 on coagulation was further assessed using the PRT assay (Figure 2B). As expected, free HP, used as an anticoagulant control, prevented any visible clot formation or recalcification. In contrast, HP-SPIONs-IL2 underwent clot formation after calcium chloride addition at all tested concentrations, indicating that the formulation did not retain the anticoagulant activity of free HP. This reduction may result from maleimide modification and self-assembly of HP on the SPION surface, which could limit accessibility of the antithrombin-binding pentasaccharide sequence responsible for anticoagulant activity [42]. Collectively, the hemolysis and PRT results demonstrate favorable hemocompatibility, characterized by minimal hemolysis and no substantial interference with coagulation under the tested conditions. In vivo bleeding risk remains to be established.

### 3.3. Cytocompatibility of HP-SPIONs-IL2

We next evaluated the cytocompatibility of HP-SPIONs and HP-SPIONs-IL2 in murine IC-21 macrophages, human THP-1 monocytes/macrophages, and the human GBM cell lines U-87 MG and LN-229. Cells were treated with 2–200 µg/mL of each formulation for 48 h, and viability was assessed by MTT assay. Both formulations were well tolerated and caused no significant reduction in cell viability, even at 200 µg/mL (Figure S5). Viability remained above 90% in all cell lines, indicating good cytocompatibility under the tested conditions.

### 3.4. Cellular uptake and IL-2 bioactivity of HP-SPIONs-IL2

To evaluate the cellular uptake of SPIONs, we performed Prussian blue staining on mouse (IC-21) and human macrophages (THP-1-derived macrophages) and glioma cell lines (LN-229 and U-87 MG) following a 24 h incubation with either HP-SPIONs or HP-SPIONs-IL2. Prussian blue staining provides a highly sensitive, cost-effective method to detect intracellular iron, yielding a vivid blue precipitate upon reaction with potassium ferrocyanide [43]. Prominent cytoplasmic blue staining confirmed the efficient internalization of both formulations, whereas untreated control cells displayed negligible signal (Figure 3A). Furthermore, comparable staining intensities between HP-SPIONs and HP-SPIONs-IL2 indicated that IL-2 conjugation did not alter nanoparticle uptake. In contrast, CTLL-2 cells and primary human T lymphocytes exhibited no appreciable Prussian blue staining after HP-SPIONs-IL2 treatment (Figure S6), demonstrating minimal nanoparticle internalization. This lack of uptake is unlikely to compromise therapeutic efficacy, as IL-2 exerts its biological activity via cell-surface receptor signaling [44, 45], rather than intracellular entry.

**Figure 3.**
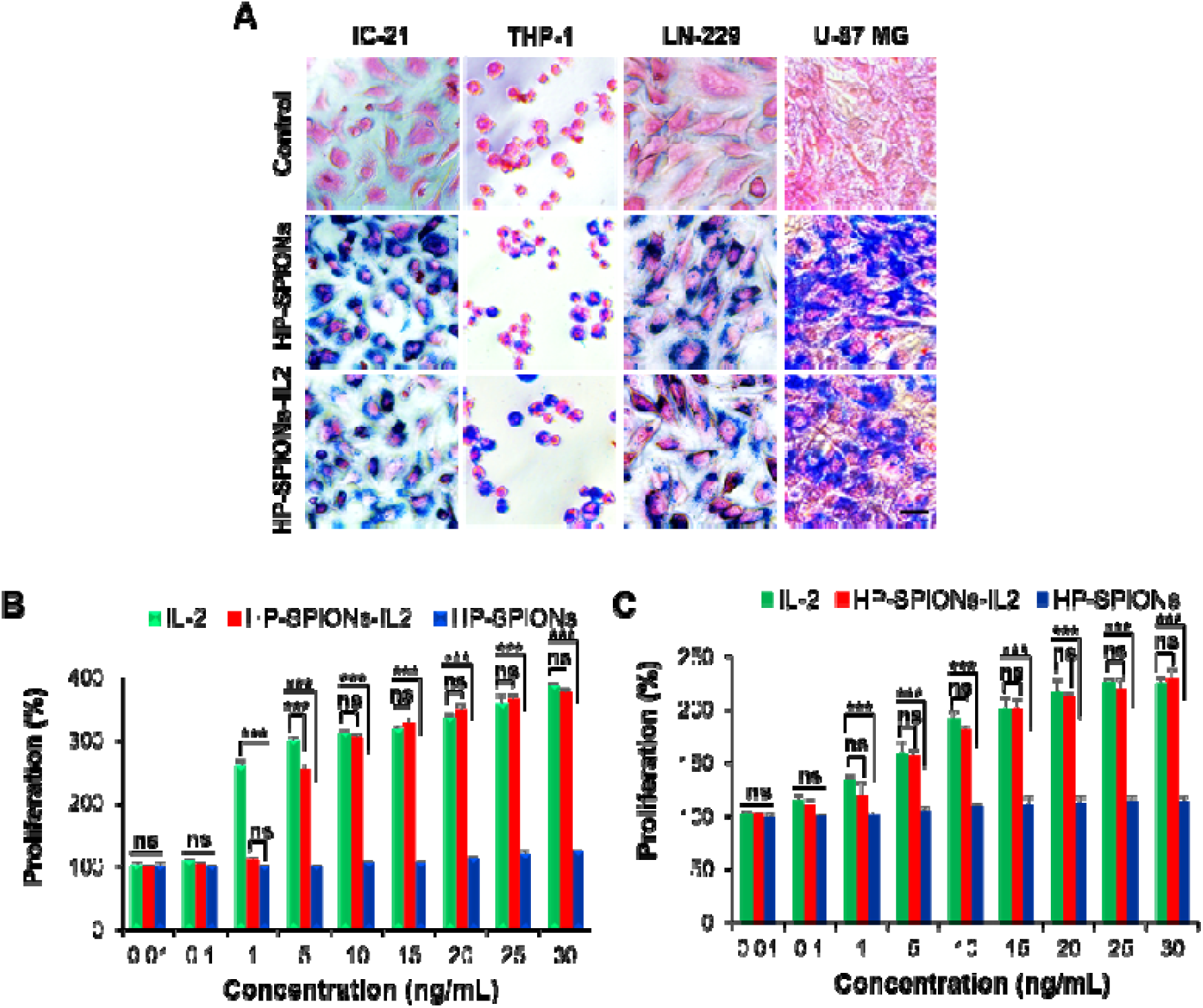
(A) Representative bright-field microscopy images of Prussian blue-stained cells treated with HP-SPIONs and HP-SPIONs-IL2 for 24 h. Cell nuclei were counterstained with nuclear red. Scale bar, 20 µm. T cell proliferative activity of HP-SPIONs-IL2 compared with free IL-2 was evaluated in (B) CTLL-2 cells and (C) human T lymphocytes. Data are presented as mean ± SD (n = 3). Statistical analysis was performed using two-way ANOVA followed by Bonferroni’s multiple-comparison test. ns, not significant; *p* < 0.05 (*), *p* < 0.01 (**), and *p* < 0.001 (***).

We subsequently assessed the biological activity of HP-SPIONs-IL2 using the IL-2-dependent mouse T cell line CTLL-2 and primary human T lymphocytes. As shown in Figure 3B and 3C, HP-SPIONs-IL2 stimulated T cell proliferation in a concentration-dependent manner, with activity comparable to free IL-2 at concentrations ≥10 ng/mL in CTLL-2 cells and ≥1 ng/mL in human T lymphocytes. HP-SPIONs without IL-2 produced responses comparable to the untreated control across all concentrations, confirming that proliferation was mediated primarily by conjugated IL-2. Thus, thiolation and conjugation to HP-SPIONs did not compromise IL-2 bioactivity, and the immobilized cytokine remained accessible for IL-2 receptor engagement. Limited nanoparticle internalization by T cells may also be advantageous because receptor-mediated internalization and degradation contribute to IL-2 consumption, particularly by regulatory T cells expressing high levels of CD25 [44, 46].

### 3.5. Macrophage oxidative responses to HP-SPIONs-IL2

As macrophages dominate the immune compartment of the GBM microenvironment, we examined the effects of HP-SPIONs and HP-SPIONs-IL2 on macrophage activation and reactive oxygen species (ROS) generation. We recently showed that HP-SPIONs are efficiently phagocytosed by macrophages and can repolarize immunosuppressive M2-like macrophages toward a pro-inflammatory M1-like phenotype [27]. We therefore hypothesized that HP-SPION treatment would be accompanied by increased intracellular ROS generation, a feature associated with pro-inflammatory macrophage activation [47, 48].

We treated IC-21 cells (mouse peritoneal macrophages) and PMA-differentiated THP-1 cells (human monocyte-derived M0 macrophages) with 50, 100, or 200 µg/mL HP-SPIONs or HP-SPIONs-IL2 for 24 h and estimated the intracellular ROS generation by DCFDA staining.

Both formulations increased green fluorescence relative to untreated controls, indicating enhanced ROS production (Fig. 4A). The response was concentration dependent and remained lower than that in LPS-treated cells, which served as a positive control for macrophage activation.

**Figure 4.**
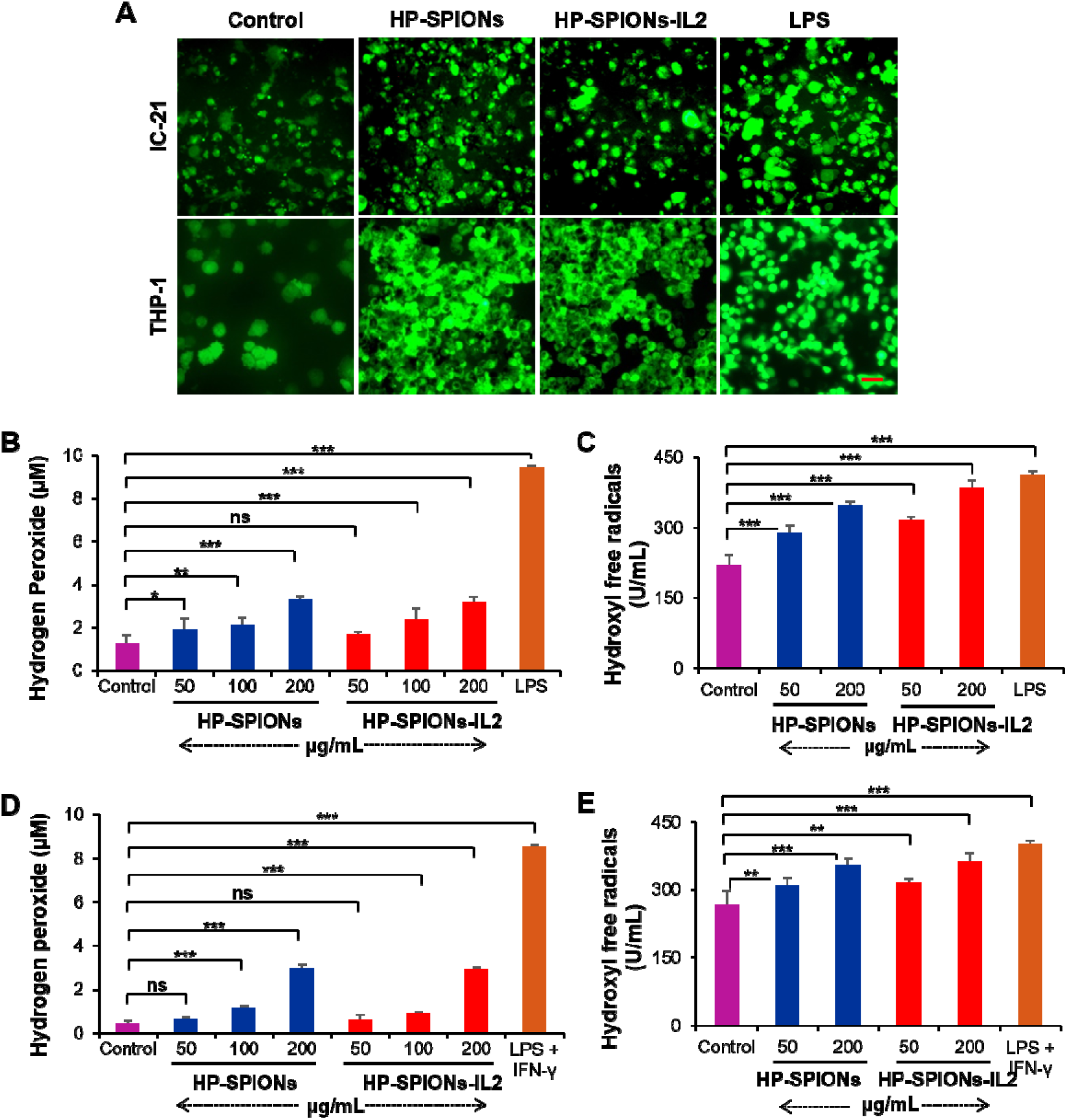
**(A)** Representative DCFDA fluorescence microscopy images of macrophages showing intracellular ROS after 24 h of treatment with HP-SPIONs or HP-SPIONs-IL2 (negative control: medium; positive control: LPS). Scale bar, 20 µm. (B) Quantitative analysis of hydrogen peroxide levels and (C) hydroxyl radical levels in culture supernatants collected from IC-21 cells after 24 h of treatment with HP-SPIONs and HP-SPIONs-IL2. (D) Hydrogen peroxide levels and (E) hydroxyl radical levels in culture supernatants collected from THP-1 cells after 24 h of treatment with HP-SPIONs and HP-SPIONs-IL2. Data are presented as mean ± SD (n = 3). Statistical analysis was performed using one-way ANOVA followed by Dunnett’s multiple-comparison test against the untreated control group. ns, not significant; *p* < 0.05 (*), *p* < 0.01 (**), and *p* < 0.001 (***).

Reactive oxygen species are important mediators of pro-inflammatory macrophage activation through redox-sensitive signaling pathways [48]. To further characterize oxidative responses, hydrogen peroxide (H₂O₂) and hydroxyl radical levels were quantified in culture supernatants from IC-21 and THP-1 macrophages (Figure 4B–E). Both HP-SPIONs and HP-SPIONs-IL2 induced concentration-dependent increases in H₂O₂ and hydroxyl radical production relative to untreated controls, with similar responses in mouse and human macrophage cell lines. HP-SPIONs-IL2 generated ROS levels comparable to those generated by HP-SPIONs, indicating that IL-2 conjugation did not diminish the intrinsic macrophage-activating properties of the nanoplatform. These findings are consistent with a shift toward a pro-inflammatory M1-like macrophage state.

### 3.6. Evaluation of the immunomodulatory activity of HP-SPIONs-IL2

To assess the immunomodulatory activity of the nanoparticle formulations, their effects on THP-1-derived macrophages and human lymphocytes were evaluated separately. In THP-1-derived macrophages, both nanoparticle formulations induced concentration-dependent TNF-α secretion (Figure 5A). TNF-α concentrations were quantified by ELISA using sigmoidal logistic standard curves (Figure S7A). HP-SPIONs-IL2 produced TNF-α levels comparable to those induced by HP-SPIONs, while LPS elicited the highest response. As TNF-α is associated with pro-inflammatory M1-like macrophage activation, these findings support the macrophage-polarizing activity of both SPION formulations [49–51]. IL-10 was also measured as an anti-inflammatory marker. Neither HP-SPIONs nor HP-SPIONs-IL2 markedly increased IL-10 production (Figure S8), further supporting a predominantly pro-inflammatory macrophage response.

**Figure 5.**
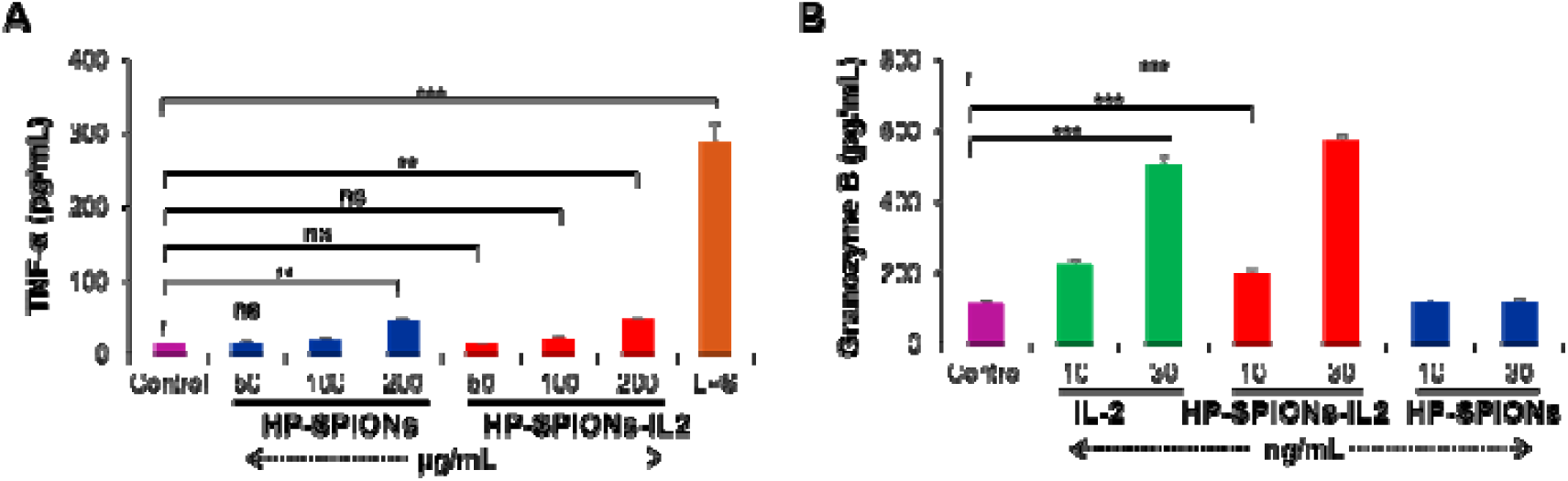
Immunomodulatory activity of nanoparticle formulations in THP-1-derived macrophages and human T lymphocytes. (A) TNF-α levels in culture supernatants collected from THP-1-derived macrophages, measured by ELISA after 24 h of treatment with HP-SPIONs and HP-SPIONs-IL2. Culture medium alone and LPS served as negative and positive controls, respectively. (B) Granzyme B levels in culture supernatants collected from human lymphocytes by ELISA after 24 h of treatment with IL-2, HP-SPIONs-IL2, and HP-SPIONs. Data are presented as mean ± SD (n = 3). Statistical analysis was performed using one-way ANOVA followed by Dunnett’s multiple-comparison test against the untreated control group. ns, not significant; *p* < 0.05 (*), *p* < 0.01 (**), and *p* < 0.001 (***).

The bioactivity of HP-SPIONs-IL2 was further evaluated in human T lymphocytes. HP-SPIONs-IL2 significantly increased granzyme B secretion in a concentration-dependent manner (Figure 5B). Granzyme B concentrations were quantified by ELISA using sigmoidal logistic standard curves (Figure S7B), and the response was comparable to that induced by free IL-2. These findings support the retention of biological activity of surface-conjugated IL-2 and its ability to stimulate cytotoxic lymphocyte activation [52].

### 3.7. In vivo evaluation of HP-SPIONs-IL2 in a syngeneic murine GBM model

We assessed the in vivo activity of HP-SPIONs-IL2 in C57BL/6 mice orthotopically implanted with SB-28 GBM cells harboring p53 and NRasV12 mutations. This syngeneic model is characterized by an immunologically ‘cold’ tumor microenvironment. Because the efficacy and safety of IL-2 depend on its concentration and duration of exposure, controlled delivery is particularly important in the central nervous system. Low IL-2 concentrations can favor regulatory T cells (Tregs) [21], whereas excessive exposure may cause cerebral edema and other toxicities [17]. Prolonged IL-2 stimulation may also contribute to T cell dysfunction [53].

To investigate a potentially localized delivery approach, HP-SPIONs-IL2 were administered subcutaneously in the cervical region near the draining lymph nodes. This route was selected to explore transport associated with the deep cervical lymph node (dCLN)–meningeal lymphatic vessel (MLV) axis, rather than relying on direct passage across the blood–brain barrier [54]. The intended benefits were improved local delivery and residence time with reduced systemic exposure; these effects were not directly evaluated in the present experiment. Following tumor establishment, mice received vehicle, HP-SPIONs, or HP-SPIONs-IL2 by subcutaneous injection into the scruff of the neck on days 9, 12, and 15 after implantation. Nanoparticle formulations were administered at 5 mg/kg; the HP-SPIONs-IL2 dose corresponded to 0.6075 µg of IL-2 per injection. Animals were subsequently euthanized, and brain tissue was collected to assess tumor burden and immune-cell infiltration.

Immunofluorescence analysis showed increased CD3^+^ and CD4^+^ T cell infiltration within the GBM microenvironment after nanoparticle treatment, with comparatively limited infiltration into the surrounding healthy brain parenchyma (Figure 6A, 6D, and 6E). HP-SPIONs alone produced a modest increase in T cell infiltration, whereas HP-SPIONs-IL2 was associated with greater infiltration and a significant reduction in GFP-positive tumor area compared with vehicle-treated controls (Fig. 6C). To further characterize the infiltrating CD4^+^ T cell population, we quantified CD4+/FoxP3+ regulatory T cells within the tumor microenvironment, examining both their absolute numbers (Fig. 6F) and their proportion of the CD4^+^ T cell population (Fig. 6G). These analyses provide an initial assessment of how nanoparticle-mediated IL-2 delivery influences the balance of regulatory and conventional CD4^+^ T cells within the tumor. Vehicle-treated mice exhibited greater body-weight loss than those receiving either HP-SPION formulation (Fig. 6B). Overall, HP-SPIONs-IL2 treatment was associated with increased intratumoral T cell infiltration and reduced GBM burden; functional antitumor activity remains to be confirmed.

**Figure 6.**
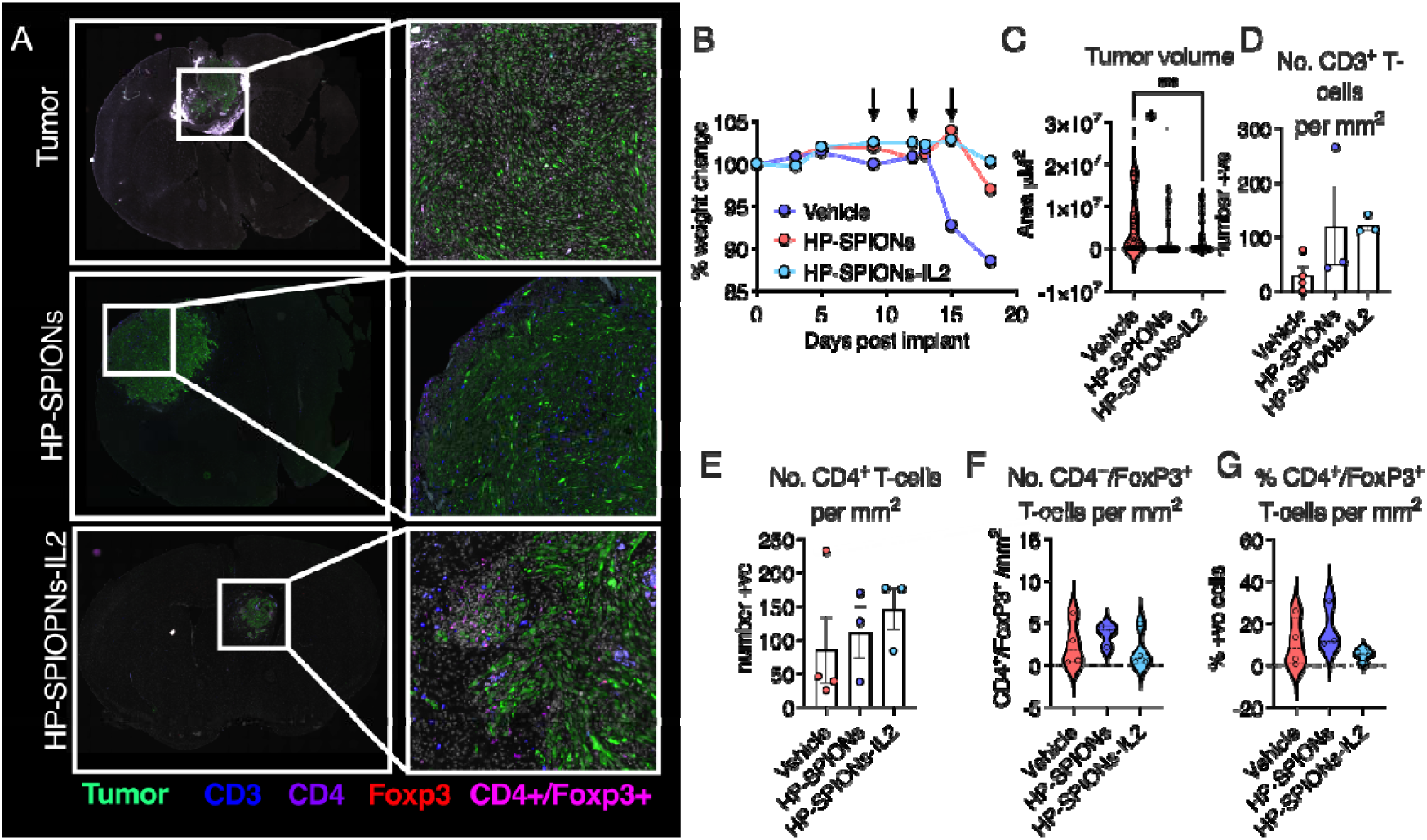
*In vivo* effects of HP-SPIONs and HP-SPIONs-IL2 in an orthotopic SB-28 GBM model. C57BL/6 mice bearing orthotopic SB-28 tumors received vehicle, HP-SPIONs, or HP-SPIONs-IL2 by subcutaneous injection into the scruff of the neck on days 9, 12, and 15 after tumor implantation. (A) Representative immunofluorescence images of coronal brain sections stained for GFP (tumor, green), CD3 (blue), CD4 (purple), and FoxP3 (red). (B) Body-weight change. (C) GFP-positive tumor area. (D–F) Numbers of CD3^+^, CD4+, and CD4+/FoxP3+ T cells, respectively, per mm² of tumor. (G) CD4^+^/FoxP3^+^ T cells as a proportion of intratumoral CD4^+^ T cells.

The combined findings suggest that HP-SPIONs-IL2 address two key barriers to GBM immunotherapy: limited T cell infiltration and an immunosuppressive myeloid microenvironment. In vitro, HP-SPIONs elevated macrophage production of TNF-α and reactive oxygen species, while conjugated IL-2 retained bioactivity, promoting human T cell proliferation and granzyme B secretion. The in vivo findings are consistent with complementary immunomodulatory effects, although intratumoral myeloid modulation and the mechanisms underlying tumor control remain to be established. Ultimately, these data support the hypothesis that cervical administration of HP-SPIONs-IL2 may promote anti-GBM immune responses. Further studies are needed to characterize CD4+ and CD8+ T cell activation, differentiation, proliferation, and effector functions, specifically granzyme B, perforin, and IFN-γ expression.

## 4. Conclusions

GBM remains a major immunotherapeutic challenge owing to its immunosuppressive tumor microenvironment, limited T cell infiltration, and dominance of tumor-associated myeloid populations. In this study, we identified HP-SPIONs as a multifunctional nanoplatform for IL-2 delivery that modulates immune responses and reduces tumor burden in the tested model. We discovered that HP-SPIONs and HP-SPIONs-IL2 activate macrophages by enhancing production of intracellular reactive oxygen species, specifically hydrogen peroxide and hydroxyl radicals, alongside enhanced TNF-α secretion. Importantly, bioconjugation of IL-2 to HP-SPIONs preserved its biological activity, inducing concentration-dependent proliferation of IL-2-responsive primary human T cells and murine T cells, with responses comparable to those induced by free IL-2. Furthermore, HP-SPIONs-IL2 enhanced granzyme B production in human T cells, demonstrating its capacity to potentiate T cell effector function.

Our in vivo findings further underscore the therapeutic potential of this platform. In the orthotopic SB-28 GBM model, both HP-SPIONs and HP-SPIONs-IL2 increased intratumoral CD3+ and CD4+ T cell infiltration, with a more pronounced response following IL-2 conjugation. Notably, HP-SPIONs-IL2 treatment significantly reduced GFP-positive tumor area, demonstrating an additional therapeutic benefit associated with IL-2 incorporation. Together, these findings indicate that the combination of HP-SPION-mediated macrophage modulation and IL-2-mediated T cell stimulation may provide complementary immunological effects that contribute to improved antitumor activity. Although further studies are necessary to establish the precise mechanisms underlying these responses, including the functional characterization of infiltrating T cell subsets, macrophage polarization, nanoparticle biodistribution, and potential systemic toxicity, the present findings provide a strong rationale for further development of this platform. Overall, HP-SPIONs-IL2 represents a promising nanoparticle-based immunotherapeutic strategy that combines innate immune modulation with adaptive immune stimulation, offering a potential approach to overcome key immunological barriers in GBM and improve the efficacy of future immunotherapeutic interventions.

## Supplementary material

Synthesis of HP-NPs, FTIR spectra, maleimide UV–visible spectra and calibration, ¹H NMR spectra, IL-2 ELISA calibration, cell viability, Prussian blue staining, cytokine ELISA calibration, Hemocompatibility assay, Human lymphocytes isolation, T cells activation and expansion, free radical assay, and IL-10 measurements.

## Acknowledgements

SR gratefully acknowledges the Tampere Institute for Advanced Study, Tampere University, Finland, for providing a postdoctoral fellowship and financial support for this research. OPO acknowledges support from the Sigrid Jusélius Foundation (#240150), Cancer Research Wales (#2547) and Rosetree Seedcord (#SC25-100148). MC acknowledges support from The Brain Tumour Charity, UK (#000754).

