## Supplemental Data 1 for "Targeted Immunomodulation of Glioblastoma using Interleukin-2-Functionalized Heparin-Coated Iron Oxide Nanoparticles"

*1. Synthesis of SPIONs*

Superparamagnetic iron oxide nanoparticles (SPIONs) were synthesized by the co-precipitation method [1, 2]. In a typical reaction, ferric chloride and ferrous chloride were mixed in a 2:1 molar ratio and dissolved in 10 mL of 0.4 N HCl. The resulting solution was immediately added to 100 mL of preheated 1.5 M NaOH under continuous stirring in a nitrogen atmosphere. The reaction was allowed to proceed for 2–3 h under magnetic stirring while maintaining the nitrogen atmosphere. The synthesized SPIONs were washed five times with distilled water, followed by two washes with a 1:1 (v/v) isopropanol–distilled water mixture, and finally washed twice with acetone. After each washing step, the nanoparticles were collected using a neodymium magnet. The final product was dried after the last wash.

*2. Amine functionalization of SPIONs*

For amine functionalization, 1 g of SPIONs was dispersed in 1 L of methanol under magnetic stirring. Subsequently, 4 mL of 3-aminopropyltriethoxysilane (APTES) was added, and the reaction was allowed to proceed for 24 h under continuous stirring. The amine-functionalized SPIONs were collected using a neodymium magnet, washed twice with methanol, and dried [1, 2].

*3. Physicochemical characterization*

FTIR spectroscopy (PerkinElmer, USA) was performed in the wavenumber range of 4000–450 cm⁻¹ to confirm amine functionalization on the SPIONs. The hydrodynamic size and zeta potential of nanoparticles at different stages of synthesis were determined using a Zetasizer Nano ZS (Malvern Instruments, UK). The size and morphology of the nanoparticles were examined using transmission electron microscopy (TEM) operated at an accelerating voltage of 200 kV on a field-emission microscope (JEOL JEM-F200, JEOL Ltd., Japan). Thermogravimetric analysis (TGA) of HP-SPIONs was performed to evaluate thermal stability and to determine the percentage of heparin attached to SPIONs using a TGA Q500 thermogravimetric analyser (TA Instruments, New Castle, DE, USA) with TA Universal Analysis software (version 6.7, Build 203). The success of IL-2 conjugation to HP-SPIONs was analyzed by Sodium dodecyl sulfate–polyacrylamide gel electrophoresis (SDS–PAGE) using Mini-PROTEAN® TGX™ precast polyacrylamide gels (Bio-Rad, USA). The samples loaded included a protein ladder (L), IL-2 (lane 1), HP-SPIONs (lane 2), thiolated IL-2–conjugated HP-SPIONs (HP-SPIONs-IL-2; lane 3), and physically mixed HP-SPIONs and IL-2 without thiolation (lane 4). The gel was visualized and imaged using a UV transilluminator (Bio-Rad, USA). Lyophilized HP-SPIONs and HP-SPIONs-IL-2 stored at −20 °C for 6 months were reconstituted, and their hydrodynamic diameter was measured to assess long-term colloidal stability.

4. *Biocompatibility assay*

*4.1. Hemocompatibility assay*

A hemolysis assay was performed using sodium citrate–stabilized human blood obtained under license from the Finnish Red Cross Blood Service, Finland, for non-patient use. Briefly, 3 mL of blood samples were centrifuged at 1600 rpm for 5 min to remove plasma and the buffy coat. The resulting red blood cell (RBC) pellet was washed five times with PBS and resuspended in PBS. Aliquots of 0.2 mL RBC suspension were mixed with 0.8 mL of HP-SPIONs or HP-SPIONs-IL-2 dispersed in vehicle (0.45% NaCl in sodium phosphate buffer) at three different concentrations (10, 100, and 200 µg/mL). The vehicle alone served as a control. PBS and distilled water were used as negative and positive controls, respectively. All samples were incubated at room temperature for 2 h with gentle mixing every 30 min. After incubation, the samples were centrifuged at 1600 rpm for 5 min, and 100 µL of the supernatant was transferred to a 96-well plate. The absorbance of released hemoglobin was measured at 541 nm using a microplate reader (Victor Nivo™, PerkinElmer, USA). The percentage of hemolysis was calculated relative to the positive and negative controls using the following equation [3]:

$\mathrm{Hemolysis}\left( \% \right)= \frac{Absorbance of test-Absorbance of negative}{Absorbance of positive-Absorbance of negative}$ × 100

*4.2.	Plasma recalcification time (PRT)*

Plasma recalcification time was evaluated using sodium citrate-anticoagulated human plasma. Blood samples were centrifuged at 2800 rpm for 15 min to obtain platelet-poor plasma. Aliquots of plasma (100 µL) were incubated with HP-SPIONs or HP-SPIONs-IL-2 at final concentrations of 10, 100, and 200 µg/mL for 10 min at 37 °C. Subsequently, calcium chloride solution (100 µL, 25 mM) was added to initiate coagulation. The samples were gently tilted, and the time required for visible clot formation was recorded as the plasma recalcification time (PRT) [4]. Plasma treated with calcium chloride alone served as the positive control, whereas plasma without calcium chloride served as the negative control. Heparin-treated plasma (2 and 5 µg/mL) was included as an anticoagulant control.

*5. Culture and maintenance of cell lines*

Mouse cytotoxic T lymphocyte, CTLL-2 cell line was purchased from Cytion. The mouse macrophage cell line, IC-21 was obtained from the American Type Culture Collection. Human glioblastoma cell lines, U-87 MG and LN-229, as well as the human monocytic leukemia cell line THP-1, previously purchased from ATCC and maintained at Tampere University, were used in this study. CTLL-2, IC-21, and THP-1 cell lines were cultured in ATCC-modified RPMI-1640 medium containing 2 mM L-glutamine, while U-87 MG, and LN-229 cells were cultured in Dulbecco’s Modified Eagle’s Medium (DMEM). Both media were supplemented with 10% fetal bovine serum (FBS) and antibiotic–antimycotic mixture. For CTLL-2 cells, the culture medium was additionally supplemented with recombinant human IL-2 (20 IU/mL). All cells were maintained at 37 °C in a humidified incubator with 5% CO_2_.

6. *Human lymphocytes isolation, T cells activation and expansion*

Lymphocytes were isolated from sodium citrate–stabilized human blood using Ficoll-Paque density gradient centrifugation. Briefly, freshly collected blood was diluted 1:1 with PBS and carefully layered over Ficoll-Paque. The samples were centrifuged at 2000 rpm for 20 min at room temperature. Following centrifugation, the peripheral blood mononuclear cells (PBMCs) layer at the plasma–Ficoll interface was carefully aspirated using a sterile pipette. The collected PBMCs were washed twice with PBS by centrifugation at 1500 rpm for 10 min to remove residual Ficoll and platelets. The final cell pellet was counted, and cell viability was assessed using the trypan blue exclusion assay. Viable lymphocytes at a density of 1 × 10^6^ cells/mL were resuspended in freshly prewarmed RPMI-1640 medium supplemented with 10% FBS. T cell activation was performed by supplementing the cultures with recombinant human IL-2 (20 IU/mL) and a CD3–CD28 bispecific antibody (bsAb; 1 µg/mL; InvivoGen). Further expansion and maintenance of the T cells were carried out according to the manufacturer’s instructions for the bsAb CD3–CD28.

7. *T cells proliferation assay*

T cell proliferation assay was performed in 96-well plates using 50 µL of CTLL-2 cells (3 × 10^3^ cells/well) or human T lymphocytes (2 × 10^4^ cells/well) per well. IL-2 and HP-SPIONs-IL-2 at various concentrations (0.01–30 ng/mL, based on IL-2 content), along with the corresponding blank HP-SPIONs, were added to the respective wells in an additional 50 µL volume. Each treatment concentration was tested in three replicate wells. Control wells received 50 µL of treatment medium without IL-2 or nanoparticles. The plates were incubated at 37 °C in a humidified atmosphere with 5% CO_2_ for 48 h. Cell proliferation was assessed using a ready-to-use MTT assay (Roche) according to the manufacturer’s instructions. Absorbance was measured at 570 nm using a Victor Nivo™ microplate reader (PerkinElmer, USA). The proliferation rate (PR) was calculated as:

$Proliferation rate \left( \% \right)= \frac{Absorbance of test}{Absorbance of control}$ × 100

8. *Prussian blue staining*

Cells were seeded into 96-well plates at a density of 5 × 10^3^ cells per well in 100 µL of culture medium. IL-2-dependent suspension cells were treated on the same day with 100 µL of HP-SPIONs-IL-2 prepared in treatment medium at a final HP-SPIONs concentration of 4 µg/mL. Cells treated with the corresponding concentration of free IL-2 alone served as controls. Adherent cells were incubated at 37 °C with 5% CO_2_ for 12–24 h to allow attachment to the culture substrate before treatment. Following attachment, 100 µL of HP-SPIONs or HP-SPIONs-IL-2 (equivalent HP-SPIONs concentration of 4 µg/mL) were added to the respective wells, while cells treated with treatment medium alone served as controls. The suspension cell line THP-1 was differentiated into adherent cells using 50 ng/mL phorbol 12-myristate 13-acetate (PMA) for 24 h, followed by three washes with PBS before treatment. After treatment, cells were incubated at 37 °C with 5% CO_2_ for 24 h. The medium was gently removed, and cells were washed twice with PBS. The cells were then fixed with 100 µL of 4% paraformaldehyde for 30 min. Following two washes with distilled water, cells were incubated for 30 min with a freshly prepared 1:1 mixture of 20% hydrochloric acid and 20% potassium ferrocyanate solution to stain intracellular iron (Prussian blue staining) [5]. Finally, cell nuclei were counterstained with nuclear fast red solution for 10 min. Images were captured under bright-field using a Zeiss Axio Vert A1 microscope (Carl Zeiss AG, Jena, Germany) at 40× magnification.

9. *Cell viability assay*

Cells were seeded into 96-well plates at a density of 5 × 10^3^ cells per well in 100 µL of culture medium. Cell viability was evaluated using the MTT assay following 48 h of exposure to increasing concentrations of HP-SPIONs nanoparticles (2–200 µg/mL) in IC-21, U-87 MG, LN-229, and THP-1 cell lines. The percentage of viable cells was calculated using the same equation described for the proliferation rate, based on absorbance measured at 570 nm for treated and control samples [4].

10. *Assessment of reactive oxygen species (ROS)*
    10.1. *Intracellular ROS detection by DCFDA staining*

IC-21 and PMA-differentiated THP-1 cells were seeded into 96-well plates at a density of 5 × 10^3^ cells per well and allowed to adapt to culture conditions for 24 h. Cells were then treated with 100 µL of HP-SPIONs or HP-SPIONs-IL-2 at an equivalent HP-SPIONs concentration of 200 µg/mL. Cells treated with treatment medium alone and lipopolysaccharide (LPS; 100 ng/mL) served as negative and positive controls, respectively. Following treatment, cells were incubated at 37 °C with 5% CO_2_ for 24 h. Cells were subsequently washed twice with PBS and incubated with DCFDA (10 µM) solution for 30 min at 37 °C in the dark. After washing to remove excess dye, images were acquired immediately using an inverted fluorescence microscope (Zeiss Axio Vert A1, Carl Zeiss AG, Jena, Germany) with excitation at 470 nm.

10.2. *Hydrogen peroxide assay*

IC-21 and PMA-differentiated THP-1 cells were seeded into 96-well plates at a density of 5 × 10³ cells per well in 100 µL of serum-free media and allowed to adapt to culture conditions for 24 h. Cells were then treated with 100 µL of HP-SPIONs or HP-SPIONs-IL-2 at an equivalent HP-SPIONs concentration of 50, 100 and 200 µg/mL in corresponding wells. Cells treated with treatment medium alone and lipopolysaccharide (LPS; 100 ng/mL) served as negative and positive controls, respectively. IFN-γ (20 ng/mL) also added with LPS as positive control in case of THP1. Following incubation at 37 °C with 5% CO_2_ for 24 h, culture supernatants were collected and analyzed for released hydrogen peroxide (H_2_O_2_) using a hydrogen peroxide assay kit (Cayman Chemical), and concentrations were calculated from a H_2_O_2_ standard curve according to the manufacturer’s instructions.

10.3. *Hydroxyl free radical assay*

IC-21 and PMA-differentiated THP-1 cells were seeded into 12-well plates at a density of 1 × 10^5^ cells per well in 500 µL of culture media and allowed to adapt to culture conditions for 24 h. Cells were then treated with 500 µL of HP-SPIONs or HP-SPIONs-IL-2 at an equivalent HP-SPIONs concentration of 50 and 200 µg/mL in corresponding wells. Treatment medium alone was used as the negative control, while LPS (100 ng/mL) served as the positive control; for THP-1 cells, IFN-γ (20 ng/mL) was added together with LPS. After incubation at 37 °C with 5% CO₂ for 24 h, culture supernatants were collected and analysed for hydroxyl free radical production using a colorimetric hydroxyl free radical assay kit (Novus Biologicals) according to the manufacturer’s instructions.

11. *ELISA-based evaluation of immunomodulatory activity of HP-SPIONs-IL2*

To evaluate the immunomodulatory activity of the nanoparticle formulations, their effects on THP-1-derived macrophages and human lymphocytes were investigated separately. For the assessment of macrophage responses, THP-1-derived macrophages were treated with HP-SPIONs or HP-SPIONs-IL2 at equivalent HP-SPION concentrations of 50, 100, and 200 µg/mL. Culture medium alone was used as the untreated control, while lipopolysaccharide (LPS; 100 ng/mL) served as a positive control. Following 24 h of incubation at 37 °C with 5% CO₂, culture supernatants were collected and analyzed for TNF-α and IL-10 levels using human ELISA kits (BosterBio), according to the manufacturer's instructions.

To evaluate the biological activity of surface-conjugated IL-2, human lymphocytes were treated separately with free IL-2 or HP-SPIONs-IL2 at equivalent IL-2 concentrations of 10 and 30 ng/mL. Corresponding HP-SPIONs without IL-2, at concentrations matching those in the HP-SPIONs-IL2 treatment groups, were included for comparison. Untreated lymphocytes served as the control. Following 24 h of incubation at 37 °C with 5% CO₂, culture supernatants were collected and analyzed for granzyme B levels using a human granzyme B ELISA kit (BosterBio), according to the manufacturer's instructions.

12. *Statistical analysis*

Data are presented as the mean ± standard deviation (SD) of three replicates. Data were organized using Microsoft Excel (Microsoft Corporation, Redmond, WA, USA), and statistical analyses were performed using JASP software (University of Amsterdam, Amsterdam, The Netherlands). Statistical comparisons among multiple groups were performed using one-way analysis of variance (ANOVA) followed by Dunnett's multiple-comparison test or two-way ANOVA followed by Bonferroni's multiple-comparison test, as appropriate. Differences were considered statistically significant at *p* < 0.05.

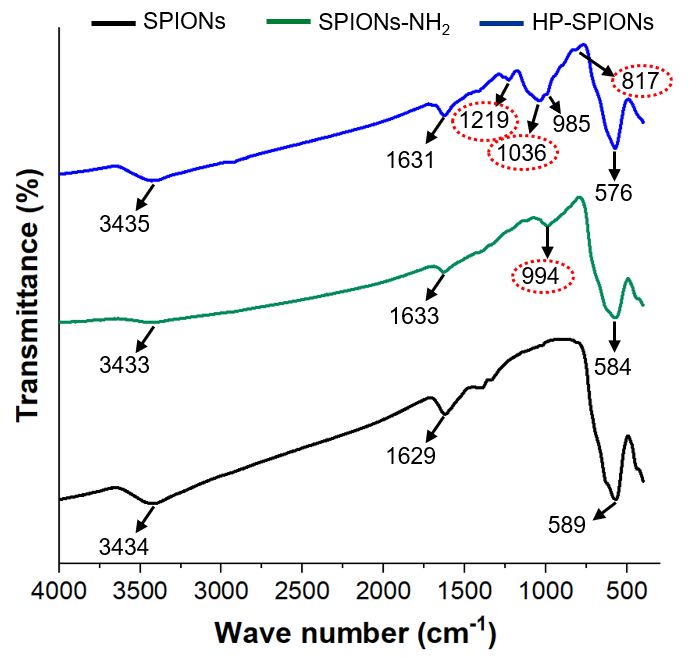

**Fig. S1.** FTIR spectra of SPIONs, SPIONs-NH_2_ and HP-SPIONs.

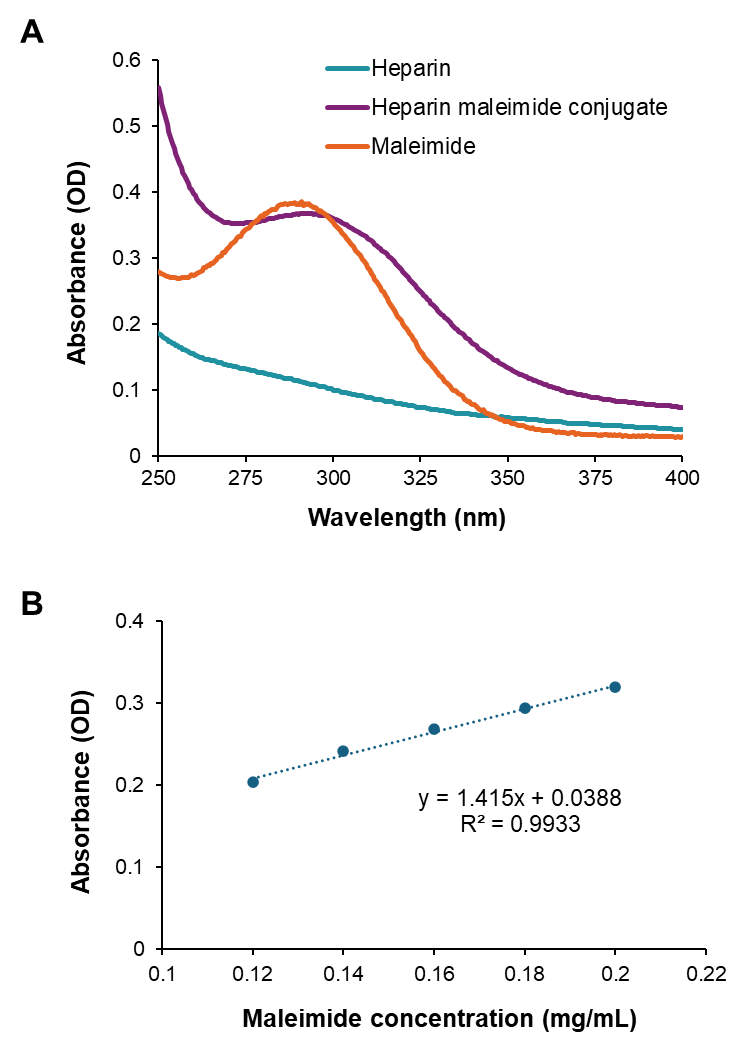

**Fig. S2.** **(A)** UV–visible spectroscopic analysis of heparin–maleimide conjugation. **(B)** Maleimide calibration curve generated from absorbance values measured at 290 nm at increasing maleimide concentrations.

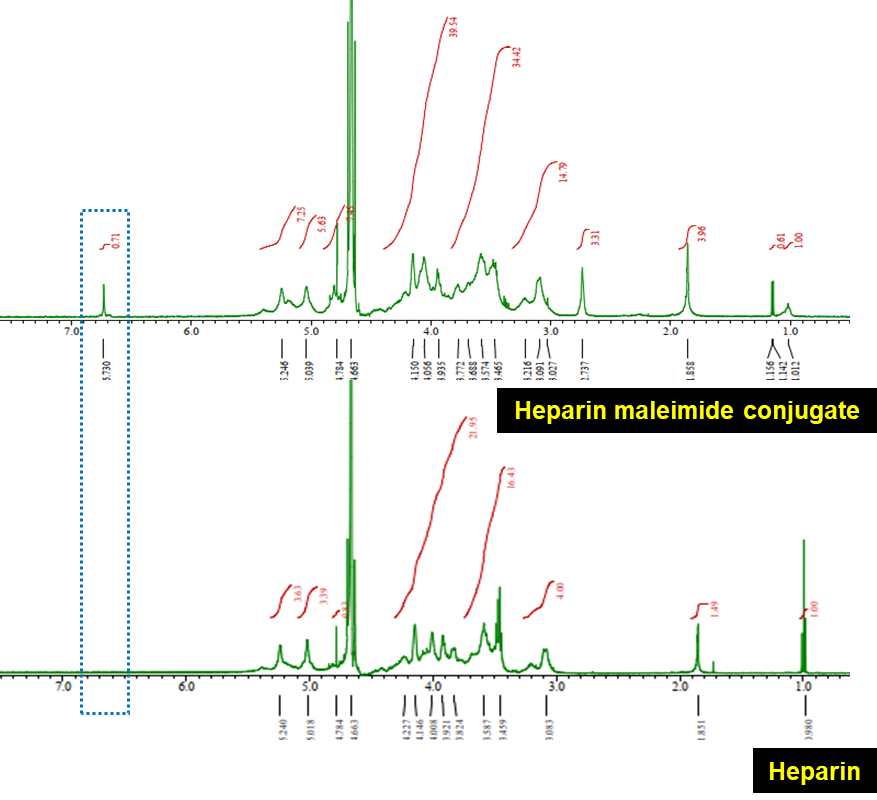

**Fig. S3.** ^1^H NMR analysis of heparin–maleimide conjugation.

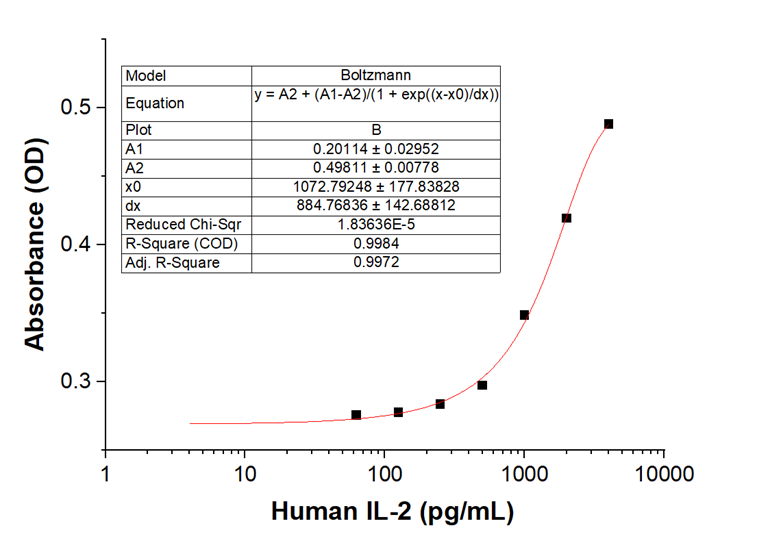

**Fig. S4.** Sigmoidal Boltzmann standard curve for IL-2 quantification generated from ELISA absorbance values obtained from a series of known IL-2 concentrations.

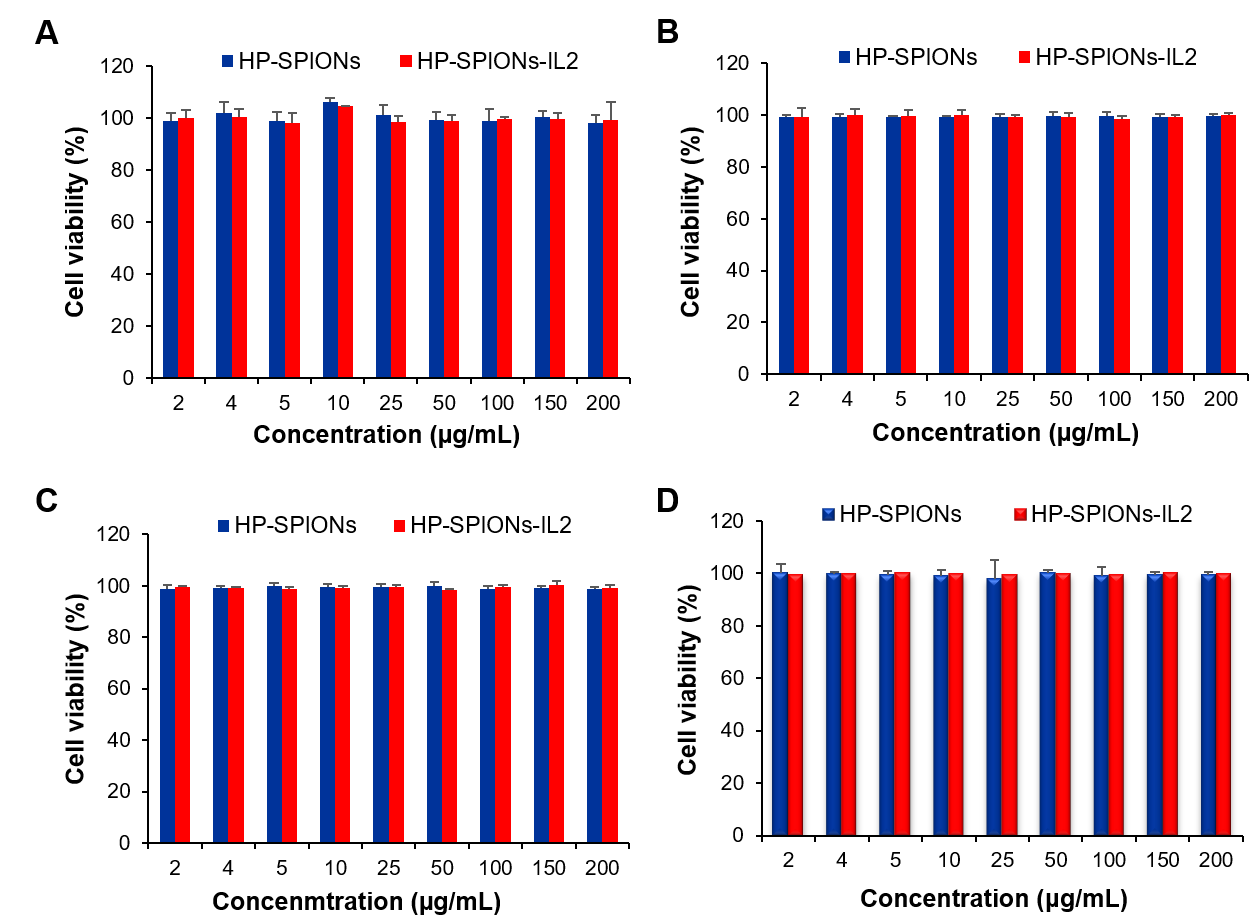

**Fig. S5.** Cell viability of IC-21 (A), THP-1 (B), U87-MG (C) and LN-229 (D) cells after 48 h of treatment.

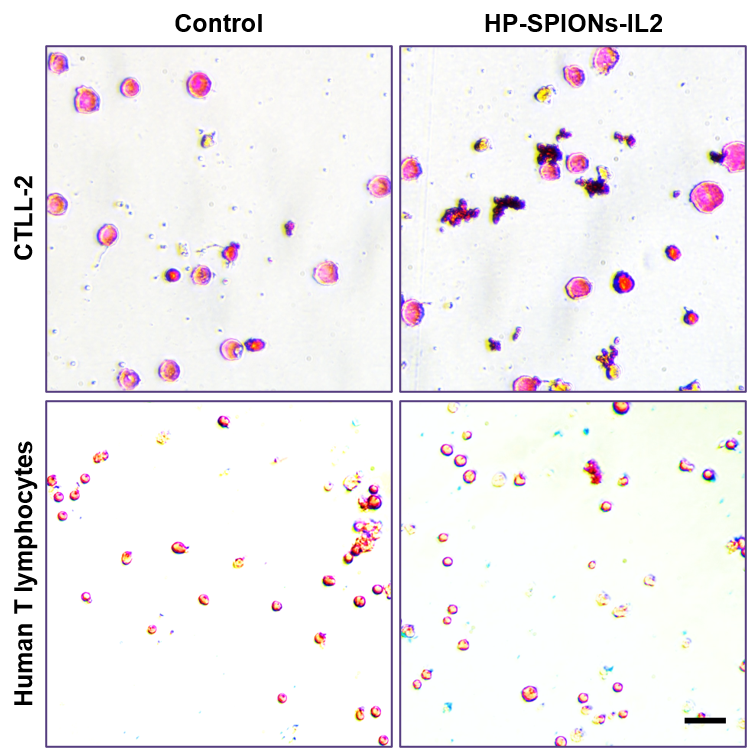

**Fig. S6.** Representative bright-field microscopic images of Prussian blue-stained CTLL-2 cells and human T lymphocytes following treatment with HP-SPIONs-IL2 for 24 h. Cell nuclei were counterstained with **Nuclear Red**. Scale bar, 20 µm.

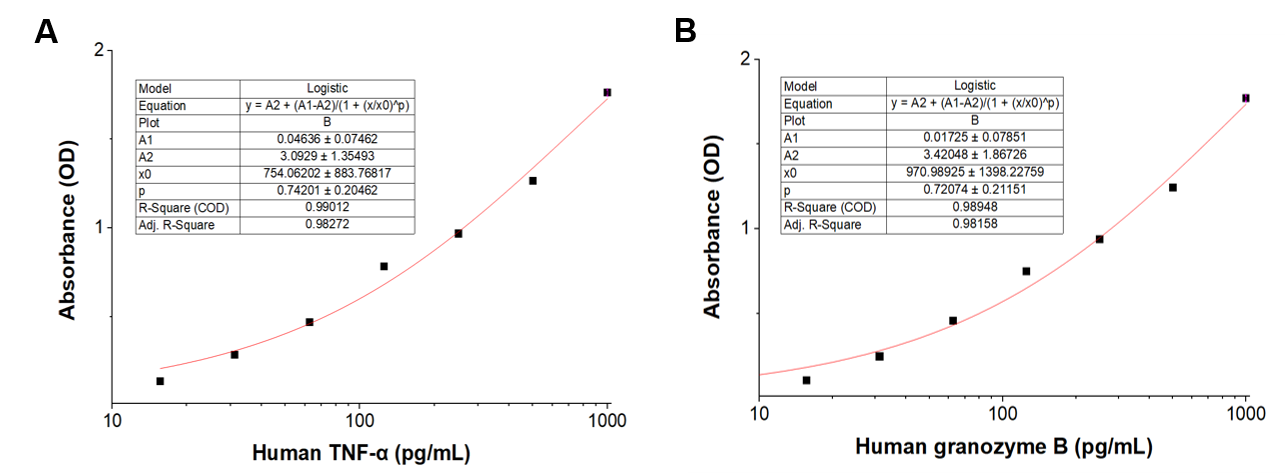

**Fig. S7.** Sigmoidal logistic standard curves for **(A) human TNF-α and (B) human granzyme B** generated from ELISA absorbance values obtained from a series of known concentrations and used for quantification of unknown samples.

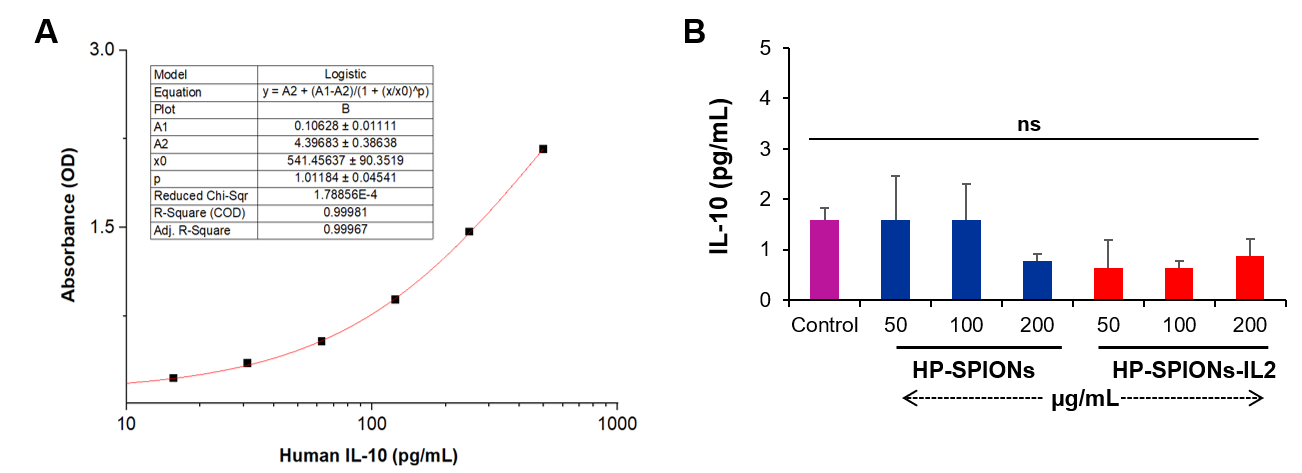

**Fig. S8.** Sigmoidal logistic standard curves for **(A) human IL-10** generated from ELISA absorbance values obtained from a series of known concentrations and used for the quantification of unknown samples. **(B)** human IL-10 levels in culture supernatants collected from THP-1-derived macrophages by ELISA after 24 h of treatment with HP-SPIONs and HP-SPIONs-IL2.
